# Maturation of swimming skototaxis in honey bees

**DOI:** 10.64898/2026.12.21.775923

**Authors:** Raina Y. Li, Fang Liu, Brooke Li, Zachary Y. Huang

**Affiliations:** International Academy Okma, Bloomfield Township, MI 48304; Department of Entomology, Michigan State University, E. Lansing, MI 48864; University of Michigan, Ann Arbor, MI 48109

**Keywords:** behavioral maturation, division of labor, phototaxis, swimming, water escape

## Abstract

Honey bee workers undergo extensive behavioral and physiological changes as they transition from nursing to foraging. Foragers exhibit stronger positive phototaxis on land than younger workers, but whether swimming skototaxis, attraction toward dark objects while stranded on water, also changes during behavioral maturation is unknown. We compared 9–12-day-old workers representing nurses and foragers of unknown age from three colonies of *Apis mellifera* (80 bees per group per colony; 480 bees total). Foragers showed significant directional clustering in all three colonies (mean resultant length, *r* = 0.304–0.370; all Holm-adjusted *P* < 0.003), whereas nurses did not (*r* = 0.041–0.123; all adjusted *P* = 0.891). Overall, 51.7% of foragers and 27.5% of nurses reached the dark sector. After accounting for colony, foragers had 2.83 times the odds of reaching the dark sector compared with nurses (95% CI: 1.94–4.15). These results indicate that swimming skototaxis is associated with behavioral maturation and that stronger positive phototaxis on land need not be accompanied by weaker skototaxis on water. The contributions of age, task and experience remain to be distinguished.

## Introduction

Honey bees (*Apis mellifera* L.) exhibit temporal polyethism: young workers generally perform tasks within the colony, whereas older workers forage outside. This transition is plastic and can be accelerated, delayed or reversed in response to colony needs (Seeley, 1982; Robinson, 1992; Huang and Robinson, 1996). Behavioral maturation is accompanied by changes in endocrine physiology, brain structure, and gene expression (Huang et al., 1994; Withers et al., 1993; Whitfield et al., 2003), as well as experience with visually guided navigation (Capaldi et al., 2000).

Visual preferences also change with behavioral maturation. Foragers exhibit stronger positive phototaxis than in-hive workers, and cGMP treatment can induce precocious positive phototaxis (Ben-Shahar et al., 2003). However, the adaptive value of light or darkness depends on context. Light may indicate an exit from a dark enclosure, whereas when stranded on water a dark object may indicate vegetation or a shoreline to reach land. Tropical canopy ants orient toward dark objects during swimming (Yanoviak and Frederick, 2014), and Japanese carpenter ants (*Camponotus japonicus*) exhibit attraction to dark targets under several adverse substrate conditions (Notomi et al., 2025). These findings raise the possibility that context-dependent visual orientation changes during honey bee behavioral maturation.

Honey bees stranded on water propel themselves across the surface by moving their wings (Roh and Gharib, 2019). They preferentially swim toward dark targets, a behavior termed skototaxis that may facilitate escape from water and can be disrupted by insecticide exposure (Liu et al., 2026). Foragers may benefit particularly from this response because they encounter water during outdoor activities, including water collection, or due to mistakes while navigating over calm water (Heran and Lindauer, 1963), whereas younger workers spend most of their time within the protected nest. Whether the strength of swimming skototaxis differs between these two types of worker bees remains unknown.

We hypothesized that swimming skototaxis is associated with behavioral maturation and predicted that foragers would exhibit stronger directional clustering and reach the dark sector more frequently than nurses. To test this prediction, we compared the swimming orientation of 9–12-day-old workers representing the nurse bees and foragers from three colonies of *A. mellifera*. We quantified the distribution of landing angles and the probability of reaching a dark visual target.

## Materials and methods

### Bee sampling

Honey bees (*Apis mellifera* L., Apidae, Hymenoptera) from three colonies were used in this study. Newly emerged workers were individually marked on the thorax with colored-paint and introduced into their respective full-sized colonies, where they developed under normal social conditions. Marked workers were collected at 9–12 days of age (day of emergence = 1 day), an age at which workers typically perform nursing tasks in normal colonies (Huang et al. 1994). Foragers were collected as returning bees with distended abdomens or with pollen on their corbiculae. These bees were of unknown chronological age, but typically over 21 days of age (Robinson 1992). Nurses and foragers were sampled from the same colony, replicated in three different colonies. A total of 80 bees per group per colony were tested (480 bees total).

### Swimming assay

The swimming assay was conducted as previously described by Liu et al. (2026), with a minor modification to the angular coverage of the dark sector. Briefly, individual bees were placed at the center of a circular arena containing water and allowed to swim toward its perimeter. A dark sector was positioned along the perimeter of the arena to provide a visual orientation cue. The mean angular coverage of the dark sector was 78.57°, representing 21.825% of the arena circumference.

To minimize potential directional biases associated with environmental cues or asymmetrical illumination, the dark sector was positioned in four different orientations (up, right, down, and left), with 20 bees tested per orientation for each caste within each colony. Each bee’s entire swimming episode was recorded using a smartphone. The video was played back on a computer and a screen capture was made when the bee first reached the perimeter of the arena. The captured image was then analyzed using ImageJ (v1.52a; Schneider et al., 2012). The landing position was recorded as an angle relative to the counterclockwise boundary of the black sector. This measurement allowed landing angles within each behavioral group to be considered together regardless of the black section location.

### Statistical analyses

Circular statistics were used to characterize the swimming orientation of nurses and foragers. For each behavioral caste within each colony, the circular mean direction and mean resultant length (*r*) were calculated, and Rayleigh tests were performed to determine whether the angular distributions deviated significantly from circular uniformity.

To determine whether bees preferentially swam toward the dark sector, chi-square goodness-of-fit tests were performed separately for each caste within each colony. The expected proportion of bees reaching the dark sector under random orientation was 21.825%, calculated from the mean angular coverage of the dark sector (78.57°/360°, based on *n* = 5 measurements of actual screen captures).

The effect of behavioral caste on skototaxis was tested using a generalized linear model (GLM) with a binomial error distribution and a logit link function. The response variable was binary, with 1 indicating that a bee reached the dark sector and 0 indicating that it reached the remaining portion of the arena. Behavioral caste and colony were included as categorical fixed effects, with nurses as the reference caste. Colony was treated as a fixed effect because only three colonies were included in the experiment. A total of 480 bees were analyzed (80 bees per behavioral caste per colony, 3 different colonies). Odds ratios and their 95% Wald confidence intervals were calculated from the estimated regression coefficients and their standard errors.

All statistical analyses were performed in R using the packages circular, readxl, and dplyr. To control the family-wise error rate, *P* values were adjusted using Holm’s sequential correction (Holm, 1979), separately for the six Rayleigh tests and the six chi-square goodness-of-fit tests. Statistical significance was assessed at α = 0.05.

## Results

Swimming orientation differed markedly between nurses and foragers. Foragers exhibited significant directional orientation in all three colonies (Rayleigh tests, *r* = 0.304–0.370, all Holm-adjusted *P* < 0.003), whereas nurses did not (*r* = 0.041–0.123, all adjusted *P* = 0.891; Fig. 1).

**Figure 1.**
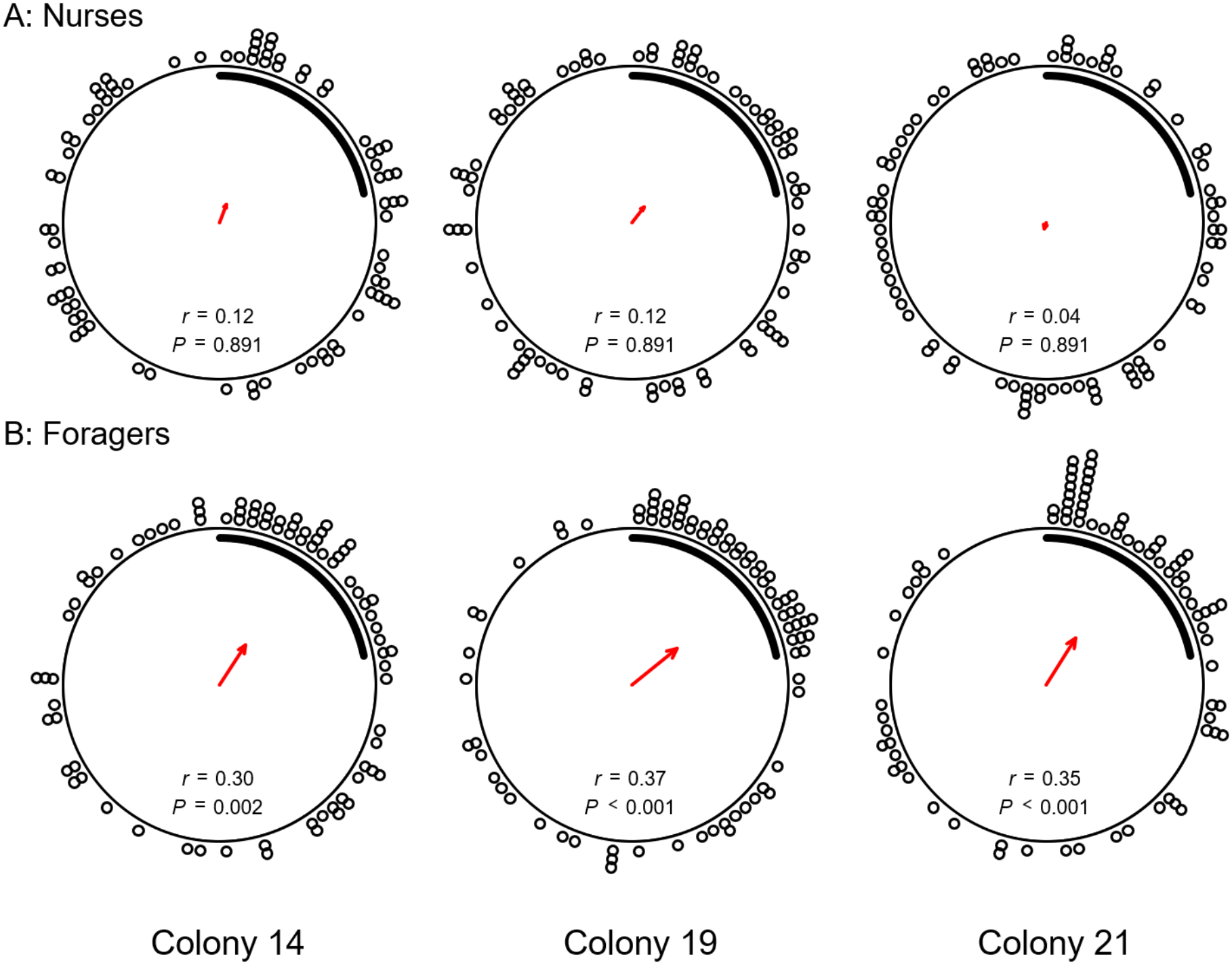
Circular scatter plots of landing angles of nurses (A) and foragers (B) from three honey bee colonies (80 bees per group per colony). Each open circle represents one bee, with observations stacked radially to improve visibility. Black arcs indicate the dark sector (0–78.57°). Red arrows indicate circular mean direction, with lengths proportional to mean resultant length (*r*). Mean resultant lengths and Holm-adjusted Rayleigh test *P* values are shown for each group.

The proportion of foragers reaching the dark sector (42.5–57.5%) significantly exceeded the expected proportion under random orientation (21.825%, based on a mean angular coverage of 78.57°) in all three colonies (χ^2^ = 20.04–59.68, all adjusted *P* < 0.001; Table 1). In contrast, the proportion of nurses reaching the dark sector (21.3–31.3%) did not differ significantly from random expectations after Holm correction (χ^2^ = 0.02–4.17, all adjusted *P* ≥ 0.124). Across the three colonies, 51.7% of foragers and 27.5% of nurses reached the dark sector. Binomial logistic regression revealed a significant effect of behavioral caste on skototaxis after accounting for colony (β = 1.042, SE = 0.195, *z* = 5.356, *P* = 8.49 × 10^−8^). Foragers had 2.83 times the odds of reaching the dark sector compared with nurses (95% CI: 1.94–4.15).

**Table 1.** Swimming skototaxis and directional orientation of nurses and foragers from three honey bee colonies.

| **Colony** | **Bees** | **Bees in dark / total** | **% in dark** | **χ<sup>2</sup>** | ***P* (χ<sup>2</sup>)** | ***r*** | ***P* (Rayleigh)** |
|---|---|---|---|---|---|---|---|
| 14 | Nurse | 24/80 | 30.00 | 3.13 | 0.153 | 0.122 | 0.891 |
| 19 | Nurse | 25/80 | 31.25 | 4.17 | 0.124 | 0.123 | 0.891 |
| 21 | Nurse | 17/80 | 21.25 | 0.02 | 0.901 | 0.041 | 0.891 |
| 14 | Forager | 34/80 | 42.50 | 20.04 | **<0.001** | 0.304 | **0.0025** |
| 19 | Forager | 46/80 | 57.50 | 59.68 | **<0.001** | 0.370 | **<0.001** |
| 21 | Forager | 44/80 | 55.00 | 51.61 | **<0.001** | 0.354 | **<0.001** |

*Note:* Chi-square goodness-of-fit tests were conducted against an expected dark-sector landing proportion of 21.825% (78.57°/360°). Holm correction was applied separately to the six chi-square tests and six Rayleigh tests. Bold indicates adjusted *P* < 0.05.

## Discussion

Foragers exhibited a consistent preference for the dark sector in all three colonies, whereas the younger workers representing nurses showed no statistically detectable directional preference. After accounting for colony, the odds of reaching the dark sector were substantially higher in foragers. These findings indicate that swimming skototaxis is associated with behavioral maturation in honey bees.

This difference is particularly interesting because foragers exhibit stronger positive phototaxis than in-hive workers on land (Ben-Shahar et al., 2003). Our results show that stronger terrestrial positive phototaxis at the group level need not be accompanied by weaker swimming skototaxis. Context-dependent visual preferences are also documented in other insects: temporarily disabling flight reverses phototactic preference in *Drosophila melanogaster* (Gorostiza et al., 2016), and adverse substrate conditions induce attraction to dark targets in carpenter ants (Notomi et al., 2025). Conversely, water immersion induces positive phototaxis in larvae of the sap beetle *Phenolia picta*, potentially facilitating escape from submerged fruits (Kishi, 2026). Thus, opposite visual responses may serve a similar escape function in different ecological contexts.

Testing terrestrial phototaxis and swimming skototaxis in the same bees would help establish whether the ability to switch visual preferences changes during behavioral maturation.

The weaker directional response of nurses could reflect differences in motivation, sensory processing or locomotor ability. The nurse-to-forager transition involves changes in brain structure and gene expression (Withers et al., 1993; Whitfield et al., 2003), and foragers gain experience with visually guided locomotion (Capaldi et al., 2000). Because propulsion on water depends on wing movements (Roh and Gharib, 2019), differences in motor control could also affect the ability to reach a visual target. Measurements of swimming velocity, duration, path straightness and initial heading would help distinguish a lack of target preference from an inability to maintain a directed trajectory.

From an ecological perspective, foragers may experience a greater risk of accidental immersion than workers performing tasks inside the nest. Strong swimming skototaxis may therefore become particularly advantageous during the foraging stage, representing an escape response that develops when it becomes ecologically relevant. Alternatively, swimming skototaxis may arise indirectly from the maturation of sensory and motor systems used in other behavioral contexts.

Our comparison cannot separate chronological age, current behavioral task and accumulated flight experience. Age-matched nurses and precocious foragers, or experienced foragers and workers that have reverted to nursing, could help distinguish these factors. In conclusion, the consistent difference between the two worker groups suggests that honey bee behavioral maturation involves changes not only in routine task-related behaviors but also in context-dependent responses that may facilitate survival outside the nest.

## Acknowledgements

We thank Xiqiao Wang for help with logistics and data collection, and Dan Wyns for managing honey bee colonies at the Michigan State University Bee Farm. ChatGPT (OpenAI, GPT-6.2) was used to assist with manuscript organization, language editing, and the development and refinement of R code. The authors reviewed and verified the resulting content and code and take full responsibility for the accuracy and integrity of the manuscript and statistical analyses.

## Data availability

Swimming angle and R code for generating Fig. 1 and Table 1 are available at https://doi.org/10.5281/zenodo.25509544

## Author contributions

Data collection: RYL, FL, BL. Methodology, FL, ZYH. Data analysis, visualization, supervision, ZYH. All authors read and approved the manuscript.

